# When and why do individuals share resources for reproduction? The impact of ecological and intrinsic factors on group breeding in burying beetles

**DOI:** 10.64898/2026.12.10.773127

**Authors:** Long Ma, Martijn Hammers, Maaike A. Versteegh, Jan Komdeur

## Abstract

Group breeding, where conspecifics share resources or nests for reproduction, is driven by a complex interplay between the fitness benefits and costs of grouping and solitary breeding. While the ecological drivers of this group breeding are relatively well documented, the extent to which ecological drivers interact with intrinsic, individual-level traits remains largely unexplored. We experimentally investigated the combined effects of ecological factors and intrinsic traits on group dynamics and reproductive success for groups and individuals involved in the burying beetle *Nicrophorus vespilloides*. Burying beetles depend on small vertebrate carcasses for reproduction and breed in pairs or facultatively social groups. Using structure equation modelling (SEM), we mapped the direct and indirect causal relationships among these factors. Our results demonstrated that resource discovery was positively correlated with carcass size but negatively impacted by interspecific competition. During the unstable initial stages of the breeding cycle, individual beetles were more likely to remain in groups on large or uncontested carcasses but tended to disperse under high intraspecific competition. Intrinsic traits, particularly body size and relative size, further mediated group-living, suggesting the presence of size-based specialization and divergent social strategies. As predicted, group formation and group breeding occurred more frequently under conditions of high resource abundance and intense interspecific pressure. However, the resulting fitness outcomes revealed a critical trade-off; while groups achieved greater collective reproductive success, benefits for group-living individuals were largely offset by the costs of within-group competition. The SEM analysis further supports these findings, revealing the roles of ecological and intrinsic factors in collectively shaping group breeding and reproductive success. Our study provides a mechanistical evolutionary framework for understanding the evolution and persistence of facultative sociality along with behaviour of individuals involved.

## Introduction

In the animal kingdom, conspecific individuals frequently aggregate to reside and reproduce collectively, forming groups that range from temporary associations to permanent societies. This phenomenon of group living is widespread across and within species, and it shows a diverse spectrum of patterns from simply mutual aggregation, to group breeding where multiple members produce offspring collectively within the same resource (Emlen, 1982; Stacey & Ligon, 1991; Brockmann, 1997; Field & Brace, 2004; Cant, 2012), and to highly organized, long-term societies (Bourke, 2011; Meunier, 2015; Downing *et al*., 2020). Unlike eusocial lineages characterized by high genetic relatedness and lifelong affiliative bonds (Heinze *et al*., 2002; Ratnieks *et al*., 2006), some species exhibit facultative sociality. In these systems, groups often consist of unrelated individuals whose association is temporally and dynamically shaped by ecological contexts (Liu *et al*., 2020a; Taborsky *et al*., 2021). Such conspecific aggregation may arise from extrinsic habitat limitations, such as those observed in colonial birds that group together on cliffs or small islands (Martin *et al*., 2000; Koenig & Dickinson, 2016), or through active conspecific attraction during the breeding season (Stephens *et al*., 2003; Philippe *et al*., 2016). The nature of these interactions fundamentally affects group size and composition (Clutton-Brock, 2009; Antunes & Taborsky, 2020), which in turn determines the fitness outcomes for both the individual and the group. This transition to a social group can provide adaptive advantages (Komdeur & Ma, 2021; Blumstein *et al*., 2023), such as the improved capability of animals to protect resources from intruders (Liu *et al*., 2020a), enhanced reproductive success (Raj Pant *et al*., 2019), and increased survival and lifespan (Ellis *et al*., 2017; Hammers *et al*., 2019; Raj Pant *et al*., 2020). Consequently, deciphering the specific drivers and fitness consequences of group living is essential for refining our understanding of how complex sociality evolves and persists across diverse taxa.

Several hypotheses have been proposed to elucidate the mechanisms underlying group formation and breeding (Stacey & Koenig, 1990; Hatchwell & Komdeur, 2000; Koenig & Dickinson, 2016). Central to these is the ecological constraints hypothesis, which posits the significance of ecological forces, such as high predation risk and intense resource competition, in influencing group formation (Stacey & Ligon, 1991; Balshine-Earn *et al*., 1998; Hatchwell & Komdeur, 2000; Heg *et al*., 2004; Stiver *et al*., 2006). When breeding alone or in pairs is costly due to these constraints, joining a group may maximize fitness benefits for all members (both immigrant and resident individuals) (Emlen, 1982; Trumbo & Wilson, 1993; Brockmann, 1997; Ebensperger *et al*., 2012; Groenewoud *et al*., 2016). While group living is often maintained by kin-selected benefits (individuals engaging in costly behaviours that benefits the genetic fitness of its relatives) (Frank, 2003; Sachs *et al*., 2004; Smith, 2014), it is increasingly recognized that that non-kin benefits play a vital role through but also by non-kin selected benefits through either reciprocity and mutualism. Specifically, reciprocity involves a “tit-for-tat” mechanism where an individual performs a costly act, with the expectation of a returned favor in the future (Watts, 2002; Clutton-Brock, 2009), for example, in Norway rats (*Rattus norvegicus*), where individuals provide food to partners who have previously helped them (Dolivo & Taborsky, 2015). Conversely, mutualism provides an immediate, shared fitness gain to all participants (Creel & Creel, 2001), such as cooperative defense of resources and territories (Heinsohn & Packer, 1995; Mappes et al., 1995; Crofoot & Gilby, 2012), more effective offspring rearing (Hayes, 2000; Clutton-brock, 2002), and long-term affiliative bonds (Gomes et al., 2009; Bray et al., 2016). Despite these advantages, group breeding entails significant evolutionary costs (Evans et al., 2019). While aggregation enhances resource access, it simultaneously intensifies intraspecific competition, often leading to high reproductive skew or suppressed reproduction (Cooney & Bennett, 2000; Taborsky et al., 2021). When resources are scarce and limited, individuals in groups may experience skewed reproductive success and lower benefits compared to those breeding in pairs or alone (Eggert & Müller, 2000; Gilchrist et al., 2004; Liu et al., 2020b). Furthermore, ecological constraints can dynamically influence group stability and individual behaviour, such as delayed dispersal or forced eviction (Heg et al., 2004; Müller et al., 2007; Hodge et al., 2011; Sun et al., 2014). In some cooperatively breeding species, high predation risk forces subordinate individuals to help more in group defense (Heg et al., 2004; Groenewoud et al., 2016), while low-quality natal territories may drive nonbreeders to disperse (Butchart et al., 2010; Kingma et al., 2021).

Social interactions and individual behaviour are ultimately mediated by intrinsic factors, including age, size and dominance and reproductive status (Creel & Waser, 1994; Groenewoud et al., 2016; Lerena et al., 2021). Variations in these traits lead to differences in social status and reproductive outcomes (Clutton-Brock & Sheldon, 2010; Nichols et al., 2010; Silk et al., 2010; Wright et al., 2019), resulting in divergent strategies in behaviour and reproduction (Müller et al., 2007; Zink & Lyon, 2015; Riehl & Strong, 2019). For instance, in wild Kalahari meerkats (*Suricata suricatta*), dominants may evict subordinates and kill their pups, with these behaviours influenced by dominant’s reproductive status and group size (Clutton-Brock & Sheldon, 2010). Consequently, the transition to group breeding represents a dynamic trade-off shaped by the interplay between ecological and intrinsic factors (Clutton-Brock, 1998; Hatchwell & Komdeur, 2000; Hopwood et al., 2015; Kingma et al., 2021). However, how these factors interact to drive the transition from solitary to group breeding remains unclear (Trumbo & Fiore, 1994; Hatchwell & Komdeur, 2000; Heg et al., 2004; Shen et al., 2017). More research is needed to clarify the combined effects of ecological and intrinsic factors on group formation and the evolutionary mechanisms of group reproduction and sociality across species.

In the present study, we aim to investigate how and why individuals live and reproduce collectively and investigate the evolutionary drivers of group breeding in the burying beetle *Nicrophorus vespilloides*. Specifically, we examine the combined impacts of ecological (e.g., carcass availability, inter- and intraspecific competition) and intrinsic factors (e.g., sex, body size and relative size) on group breeding and its associated fitness benefits. Burying beetles are an ideal model for studying social evolution due to their remarkable behavioural plasticity (Trumbo & Wilson, 1993; Liu et al., 2020a; b; Ma et al., 2022, 2025b; Potticary et al., 2024). These beetles rely exclusively on small vertebrate carcasses for reproduction, preparing them as edible resources for their offspring (Trumbo & Fiore, 1994; Scott, 1998; Trumbo, 2016). They exhibit considerable flexibility in their breeding systems and social behaviours (Eggert & Sakaluk, 2000; Smiseth, 2019; Liu et al., 2020a; Richardson & Smiseth, 2020; Potticary et al., 2024). Besides typical pair breeding, with both sexes coordinating in carcass preparation and offspring care (Steiger *et al*., 2008; Wang *et al*., 2021), multiple beetles may form facultative social groups to co-breed on a single carcass. Within these groups, beetles collaborate in carcass preparation and provide care for shared broods (including those not produced by themselves) (Eggert & Sakaluk, 2000; Müller et al., 2007; Eggert et al., 2008; Liu et al., 2020a; b). Building upon observations of the burying beetle breeding cycle, the reproductive process can be viewed through a functional five-phase framework: (1) Search phase (discovery); (2) Assembly phase (initial colonization); (3) Incubation phase (colonization outcome); (4) Provisioning phase (development); and (5) Dispersal phase (productivity) (Figure 1) (Parrish et al., 1997; Parrish & Edelstein-Keshet, 1999; Anderson & Franks, 2001; Ward & Webster, 2016; Potticary et al., 2024). Distinguishing these distinct phases is essential, as the ecological pressures, social dynamics, and behavioural shifting throughout the cycle influence the ultimate success or failure of group reproduction.

**Figure 1.**
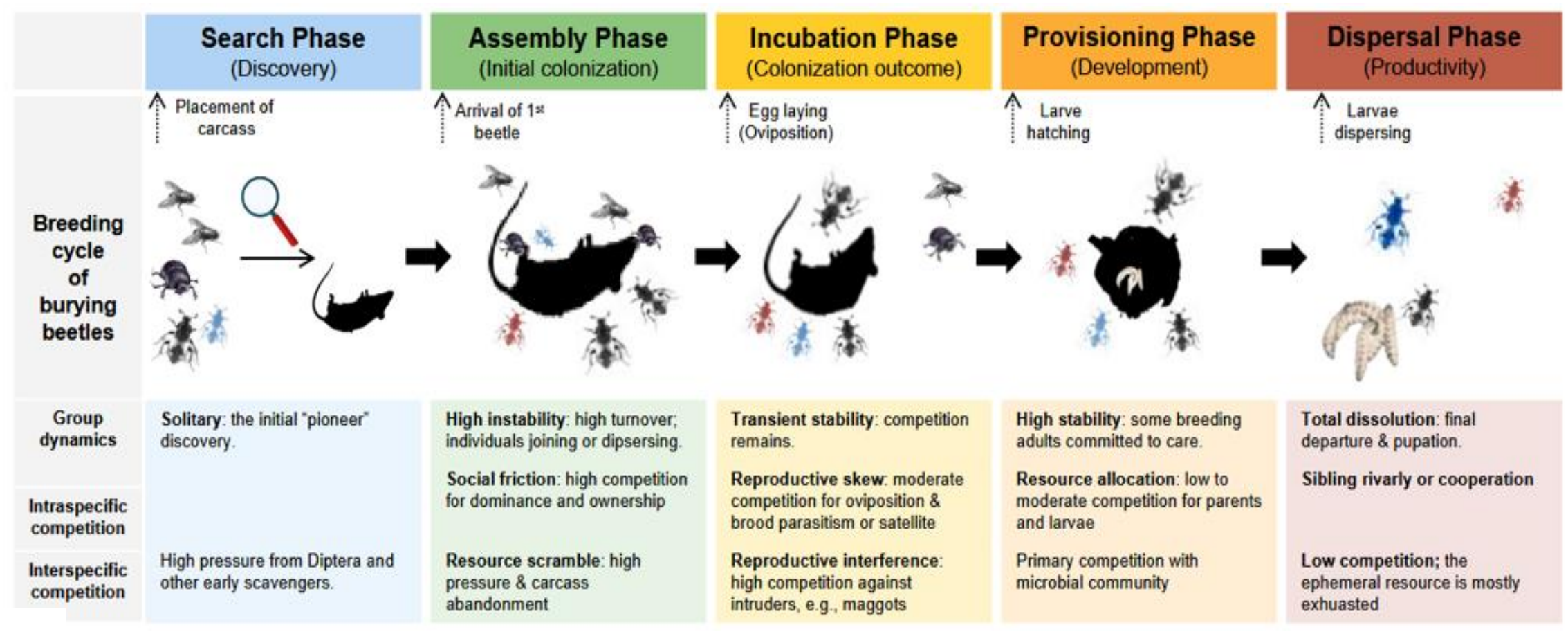
Chronological succession of the burying beetle *N. vespilloides* carcass utilization, group dynamics, and reproductive cycle. The timeline illustrates the five functional phases (or biological processes) from resource discovery and colonization to offspring development and dispersal. (1) **Search phase (Discovery):** the time interval from carcass placement (*T_0_*) to the arrival of the first pioneer burying beetle *N. vespilloides*. This phase measures the efficiency of the beetles’ multiple sensory search and resource visibility in the environment. If a lone male arrives first and no females appears, it may broadcast pheromones to attract a mate. In areas of high density, multiple beetles may arrive in rapid succession, leading to immediate intrasexual fighting. However, interspecific pressure is high, as the carcass is unprotected, emitting volatiles that attract early scavengers, such as flies (Diptera) and other silphids competing to monopolize the resource (Trumbo, 1992; Chen et al., 2025). (2) **Assembly phase (Initial colonization)**: the period spanning from the first arrival to the onset of oviposition (egg-laying). This is a period of fluid group dynamics and transient membership, characterized by individuals joining or departing the carcass freely. While multiple individuals in such unstable groups may collaborate to move and bury the carcass, intense intraspecific competition (with-group conflict) occurs as beetles fight for dominance and ownership (Eggert & Müller, 1992; Ma et al, 2022; Müller et al., 2007). It is suggested that groups are more effective at defending the resource against intruders and microbial decay. However, heavy pressure from large scavengers or predators can disrupt the assembly process, often leading to carcass abandonment (Chen et al., 2025, Liu et al., 2020a, Trumbo & Fiore, 1994). (3) **Incubation phase (Colonization outcome)**: the stage from oviposition (egg-laying) to the first appearance of hatched larvae. The phase represents the transient stability of social associations, and successful oviposition (colonization) measures the group’s ability to successfully secure the resource from competitors and initiate reproduction. In this phase, intraspecific reproductive competition is high, where females may compete for oviposition. Reproductive dominance is often skewed toward the largest (dominant) individuals. Subordinate ‘satellite’ males may attempt to obtain sneak mating opportunities before departing, siring a small proportion of the brood, while subordinate females may act as brood parasites (Eggert & Müller, 2011, Ma et al., 2025b; Richardson et al., 2021). On larger carcasses, co-breeding may occur, where individuals share the brood and tolerate each other, avoiding infanticides. Also, group members must defend the brood from two main threats, i.e., fly maggots and microbial competitors. Failure to suppress rapidly growing maggots at this stage typically leads to total reproductive failure (Sun et al., 2014). (4) **Provisioning phase (Development):** the period from larval hatching until larvae reach maximum physiological growth. This phase marks a critical transition to stable associations, with a focus on parental investment. Adult residents remain with the brood, guarding and provisioning them while actively applying antimicrobial secretions to the carcass. Intraspecific dynamics shift from early competition to either cooperative or solitary care, though conflict may arise over resource allocation between parents and larvae (Royle & Hopwood, 2017; Richardson et al., 2021; Potticary et al., 2024). The primary interspecific threat in this phase is the microbial community. (5) **Dispersal phase (Productivity):** from resource depletion to the departure of both larvae and adults. This final stage represents the total dissolution of the group and serves as the ultimate measure of fitness and productivity. During the transition into this phase, larvae may compete intensely for the remaining carcass, which directly determines final larval mass and survival. Both larvae and adults eventually disperse from the site to complete the cycle.

Previous research suggests that group breeding and cooperative behaviour of individuals involved arise when reproductive opportunities are limited by carcass scarcity or high population density (Eggert & Müller, 1992; Trumbo, 1992; Chen et al., 2020; Liu et al., 2020b). While larger carcasses provide more ‘bonanza’ resources, their rarity and indivisibility lead to intense competition (Wilson & Fudge, 1984; Eggert & Müller, 1992; Trumbo, 1992; Scott, 1998; Müller et al., 2007). Group breeding is found to provide mutualistic benefits (see Table 1 for an overview of potential factors that influences group breeding) (Trumbo & Fiore, 1994; Komdeur et al., 2013; Sun et al., 2014; Chen et al., 2020), such as enhanced group defense, which enables individuals to secure vital breeding resources by collectively defending against intruders. Other potential advantages, like shared tasks in carcass preparation and offspring care, need more research (Liu et al., 2020a; Ma et al., 2022, 2025a). However, these benefits are often counterbalanced by significant reproductive costs (Müller et al., 1990; Eggert & Müller, 1992; Richardson & Smiseth, 2020), and the net fitness benefits appear to vary across burying beetle species (Komdeur et al. 2013; Sun et al. 2014; Liu et al. 2020b). For instance, the benefits of group breeding in terms of carcass defense and reproduction are evident in *N. tomentosus* but not in *N. vespilloides* (Scott, 1994, 1998; Komdeur et al., 2013). Despite the established role of ecological drivers on group formation and breeding (Eggert & Müller, 1992; Trumbo & Wilson, 1993; Trumbo & Fiore, 1994; Liu et al., 2020a), these factors are often investigated in isolation, with intrinsic factors receiving comparatively little attention. Crucially, it remains unclear how ecological environments and individual intrinsic traits interact to affect group breeding, the resultant fitness benefits, and individual decisions to stay with or leave a group (i.e., immigration vs. emigration) (Table 1).

**Table 1.**
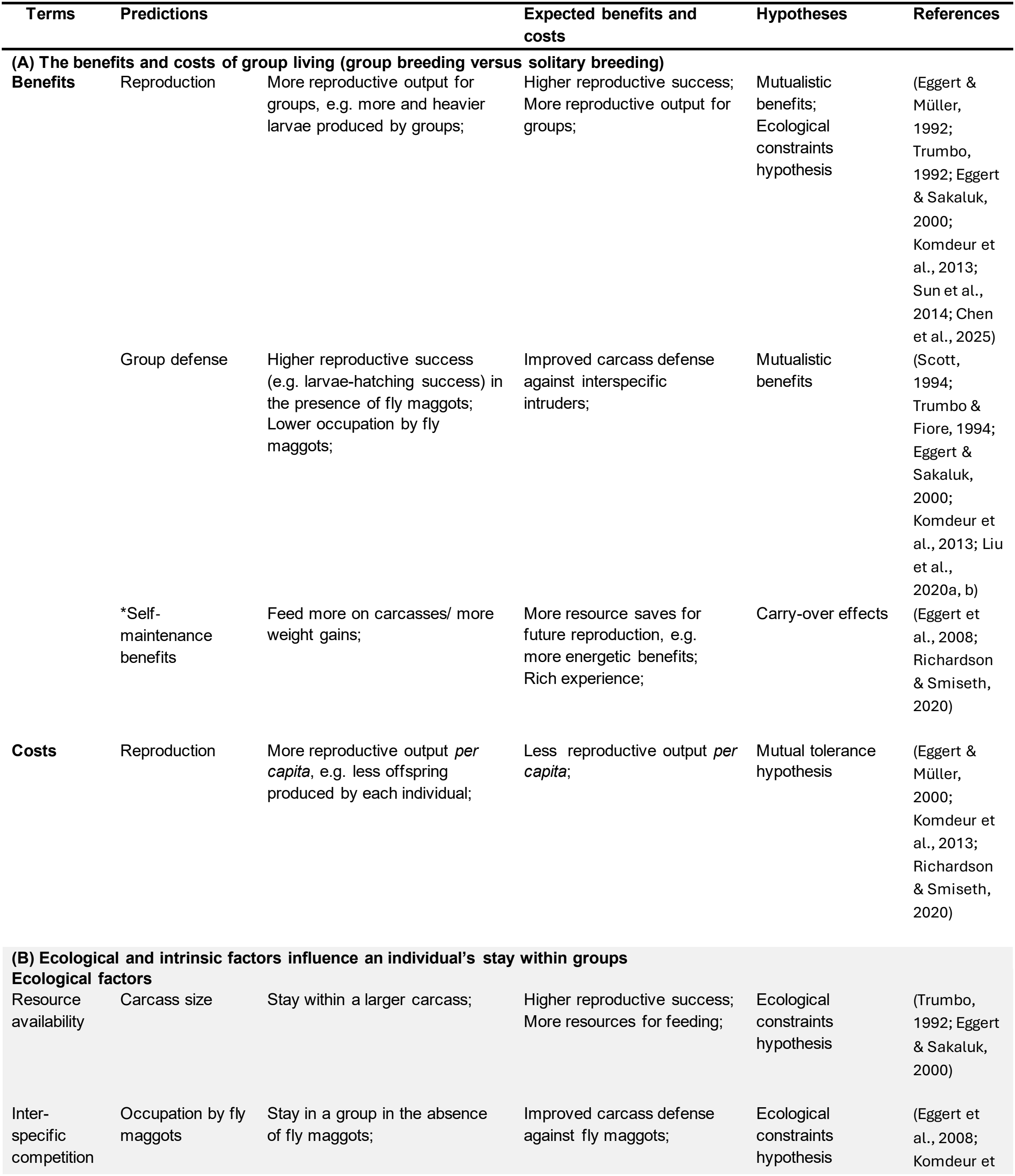
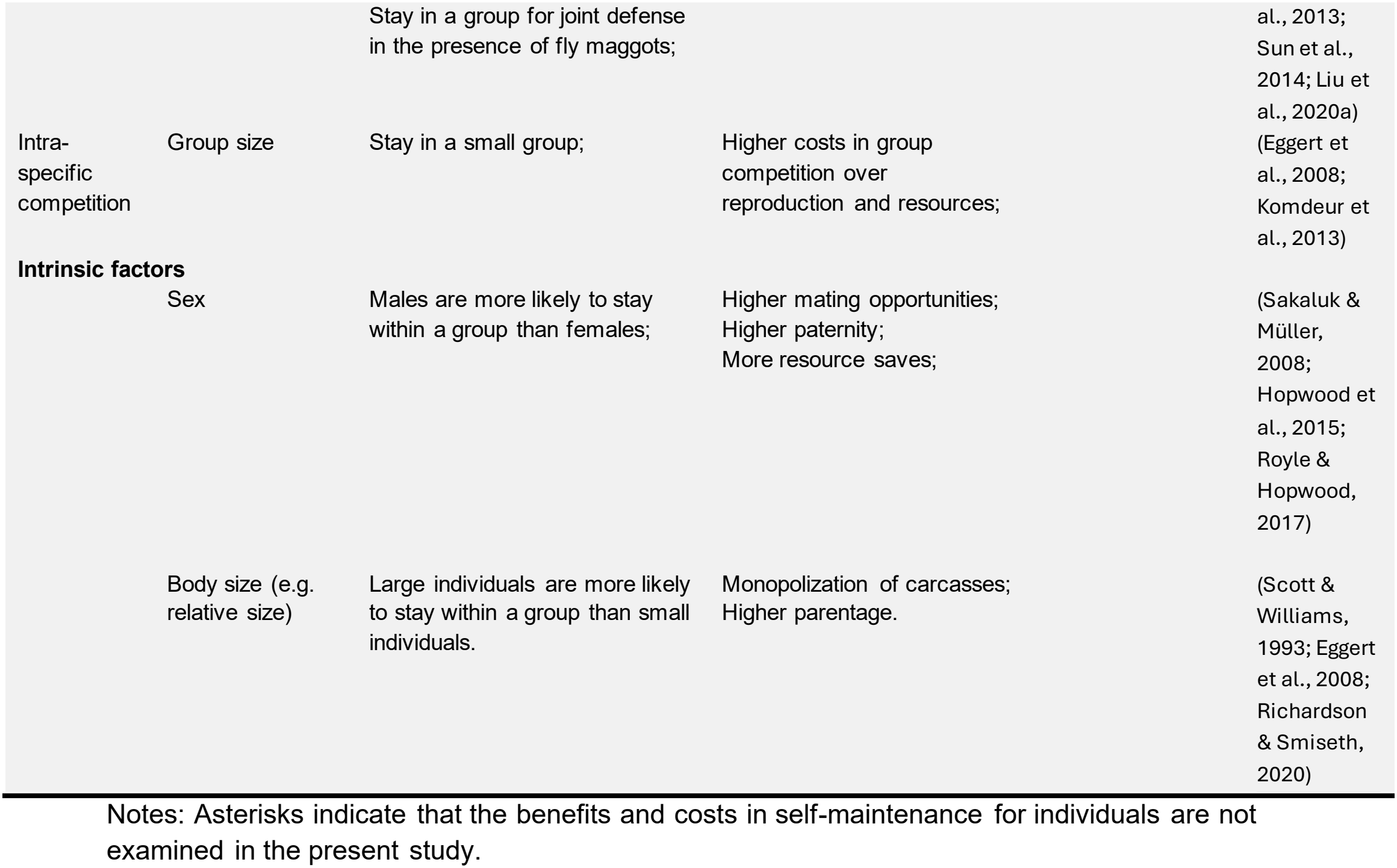
Summary of predictions and the underlying factors causing group living in burying beetles: (A) the underlying causes of group living and breeding and its expected benefits and costs, and (B) factors influencing an individual’s dispersal behaviour (stay within groups or not) in burying beetles.

| **Terms** | **Predictions** |  | **Expected benefits and costs** | **Hypotheses** | **References** |
|---|---|---|---|---|---|
| **(A) The benefits and costs of group living (group breeding versus solitary breeding)** |  |  |  |  |  |
| **Benefits** | Reproduction | More reproductive output for groups, e.g. more and heavier larvae produced by groups; | Higher reproductive success;<br>More reproductive output for groups; | Mutualistic benefits;<br>Ecological constraints hypothesis | (Eggert & Müller, 1992; Trumbo, 1992; Eggert & Sakaluk, 2000; Komdeur et al., 2013; Sun et al., 2014; Chen et al., 2025) |
|  | Group defense | Higher reproductive success (e.g. larvae-hatching success) in the presence of fly maggots;<br>Lower occupation by fly maggots; | Improved carcass defense against interspecific intruders; | Mutualistic benefits | (Scott, 1994; Trumbo & Fiore, 1994; Eggert & Sakaluk, 2000; Komdeur et al., 2013; Liu et al., 2020a, b) |
|  | *Self-maintenance benefits | Feed more on carcasses/ more weight gains; | More resource saves for future reproduction, e.g. more energetic benefits;<br>Rich experience; | Carry-over effects | (Eggert et al., 2008; Richardson & Smiseth, 2020) |
| **Costs** | Reproduction | More reproductive output *per capita*, e.g. less offspring produced by each individual; | Less reproductive output *per capita*; | Mutual tolerance hypothesis | (Eggert & Müller, 2000; Komdeur et al., 2013; Richardson & Smiseth, 2020) |
| **(B) Ecological and intrinsic factors influence an individual’s stay within groups** |  |  |  |  |  |
| **Ecological factors** |  |  |  |  |  |
| Resource availability | Carcass size | Stay within a larger carcass; | Higher reproductive success;<br>More resources for feeding; | Ecological constraints hypothesis | (Trumbo, 1992; Eggert & Sakaluk, 2000) |
| Inter-specific competition | Occupation by fly maggots | Stay in a group in the absence of fly maggots;<br>Stay in a group for joint defense in the presence of fly maggots; | Improved carcass defense against fly maggots; | Ecological constraints hypothesis | (Eggert et al., 2008; Komdeur et al., 2013; Sun et al., 2014; Liu et al., 2020a) |
| Intra-specific competition | Group size | Stay in a small group; | Higher costs in group competition over reproduction and resources; |  | (Eggert et al., 2008; Komdeur et al., 2013) |
| **Intrinsic factors** |  |  |  |  |  |
|  | Sex | Males are more likely to stay within a group than females; | Higher mating opportunities;<br>Higher paternity;<br>More resource saves; |  | (Sakaluk & Müller, 2008; Hopwood et al., 2015; Royle & Hopwood, 2017) |
|  | Body size (e.g. relative size) | Large individuals are more likely to stay within a group than small individuals. | Monopolization of carcasses;<br>Higher parentage. |  | (Scott & Williams, 1993; Eggert et al., 2008; Richardson & Smiseth, 2020) |

Notes: Asterisks indicate that the benefits and costs in self-maintenance for individuals are not examined in the present study.

Our study on wild European burying beetles *N. vespilloides* has four primary aims. First, to understand why and how individuals form groups and reproduce collectively, potentially through conspecific aggregation, we investigated how carcass size and inter-/intra-specific competition influence resource discovery. We hypothesized that ecological constraints, specifically small carcasses and heightened interspecific competition, would reduce the likelihood of beetles discovering and occupying carcasses. Furthermore, we predicted the interactive effects between these factors, such that larger carcasses, though easier to locate, would attract more interspecific competitors, thus intensifying interspecific competition. Second, to uncover group dynamics and associated individual behaviour, we examined the impact of both ecological variables and individual intrinsic states (e.g., body size and sex) on dispersal behaviour, i.e., whether individuals remain with or leave groups (Table 1). We expected that at the initial unstable stages of the breeding cycle (i.e., the assembly and incubation phases), individuals tend to remain in groups with abundant resource and low competition. Also, we expected individuals to modify their behaviour within groups based on intrinsic traits, such as that larger individuals, who possess a competitive advantage, are more likely to remain in groups, but may disperse more readily when resources available for breeding are limited (Müller et al., 1990, 2007; Royle & Hopwood, 2017). Third, to determine whether group breeding confers reproductive benefits at both the group and individual levels, we assessed overall group success and individual *per capita* reproduction (Shen et al., 2017; Liu et al., 2020a). Given the positive correlation between resource availability and breeding success (Table 1) (Trumbo, 1992; Trumbo & Fiore, 1994; Komdeur et al., 2013; Chan et al., 2019), we predicted that group breeding is more common on larger carcasses and would provide mutualistic benefits by enhancing group defense and increasing reproductive success for the group and its members. Fourth, to provide insights regarding the mechanisms driving the evolution of group breeding, we used structural equation modelling (SEM) to map the causal relationships among ecological factors, social environments, and individual intrinsic state and behaviour within groups.

## Methods

### Study area and study population

The field study was carried out at the estate ‘De Vosbergen’ (53°08’N, 06°35’E), Eelde, the Netherlands. This study area, approximately 50 ha, consists of mixed coniferous and deciduous forest interspersed by areas of open grassland. In this region, *N. vespilloides* is the dominant species of European burying beetles, prevalent throughout Western Europe, while other common species such as *N. humator* and *N. investigator* are also recorded. Given their ability to locate carcasses and other individuals from long distances and their strong flight capability (Dekeirsschieter et al., 2011; Potticary et al., 2024), all observed beetles can be considered part of a local population. The reproductive season for the burying beetle *N. vespilloides* in this area typically begins in late April and lasts until early October each year.

### Data collection and field procedures

The data used in this study were collected over three years (2016, 2017 and 2018). To account for seasonal variation in beetle population abundance and reproductive activity (Dekeirsschieter et al., 2011; Burke et al., 2024), we sampled three distinct phenological periods over three years: (1) late-spring/early-summer (from April 15 to June 10 in 2017 and 2018), (2) late summer (from July 20 to September 10 in 2016), and (3) autumn (from September 20 to October 20 in 2017). This multi-year distribution allowed us to monitor specific seasonal peaks while minimizing the cumulative pressure of manipulative experimentation on the local population. During each observational period, we set up experimental buckets to the forest two to three times, deploying 40 to 50 buckets each time. The buckets were distributed evenly across the study area with a minimum distance of approximately 50 m between them. Each bucket (bucket dimension shown in Appendix: Figure S1) was filled with 9.0 cm of soil, with the soil level kept about 8.0 cm below the ground level. To facilitate entry of burying beetles and other invertebrates, five ground-level holes (diameter: 2.5 cm) were made in the sides of each bucket (ground-level diameter of bucket: 26 cm). These openings allowed burying beetles and other invertebrates to detect the scent of the mouse carcasses effectively (Komdeur et al., 2013). To track burying beetles and other invertebrates that dispersed from the bucket, an L-shaped tube was installed at the level of the internal soil surface (the “dispersal exit”), which connected to an underground transparent bottle (the “dispersal trap”). This design accurately monitored the presence of burying beetles in the bucket and their dispersal behaviour, because the height difference between the entry holes and the soil surface made it difficult for burying beetles to exit via the side holes, whereas the down-pointing dispersal tube provided an accessible exit path. These allowed beetles attracted to the carcass to enter freely, while also capturing those that chose to disperse or were chased away from the bucket into the dispersal trap by competitors (Eggert & Müller, 2000; Beeler et al., 2002). Each bucket was covered with a lid to prevent access by mammals, birds, and other larger predators.

To unravel how ecological and intrinsic factors influence resource utilization, group dynamics, and reproductive process, we developed a refined, unified chronological framework of the burying beetle’s breeding cycle, which categorizes the cycle into five distinct functional phases (Figure 1)(Parrish & Edelstein-Keshet, 1999; Anderson & Franks, 2001; Ward & Webster, 2016; Potticary et al., 2024). This framework allows us to differentiate between the initial search and utilization for ephemeral resources and the subsequent social and reproductive outcomes. To investigate how carcass size interacts with inter- and intra-specific competition to influence carcass discovery, group formation and dynamics and the associated fitness benefits, we chose mouse carcasses within a weight range that *N. vespilloides* can utilize for reproduction (5.0 to 35.0 g) (Eggert & Müller, 1992). Each mouse carcass was individually weighed to the nearest 0.01 g using electronic scales and placed on the top of the soil in the buckets. Carcasses were thawed overnight at room temperature on the day before use. Each bucket was monitored daily between 9 a.m. and 6 p.m. until one of the following three outcomes occurred: (1) successful reproduction by *N. vespilloides* with larvae dispersing, (2) reproductive failure, that is, the breeding attempt was abandoned or unsuccessful, or (3) the carcass was not discovered by *N. vespolloides*, e.g., no burying beetles found within five days after the initial observation, or the carcass was entirely consumed within five days by other scavengers (Trumbo & Bloch, 2000). To maintain balanced sample sizes, carcasses heavily scavenged by non-target invertebrates (> 85% consumption within 48 hours) were replaced the following day (n = 23 replacements out of 259 total trials), and the bucket was reintroduced into the experiment.

For carcasses successfully discovered by *N. vespilloides*, the following data were recorded daily: (1) carcass weight, (2) the degree of burial - estimated according to the fraction of the mouse above ground, burial depth in the soil, and carcass roundness close to 100%-sphere (De Gasperin et al., 2016), (3) number and identity of individuals (using individual marking), their sex (determined by dimorphic abdomen segments ; Ma et al., 2022), and body size (measured by pronotum width using digital calipers; accuracy: 0.01 mm) of *N. vespilloides* found in each bucket and in dispersal trap. To minimize disturbance, carcasses were not removed from the buckets during observations. Resident beetles were gently removed, measured, and immediately returned to the buckets. Each individual recorded in a bucket was uniquely marked by making small holes in the elytra using a 00-sized insect pin. Beetles recovered from the dispersal traps were recorded and released into the forest, approximately 50m away from the study site. This distance was chosen to prevent immediate recapture while minimizing significant disturbance to local population density. During all observational periods, as measures for the pressure of interspecific competition, we monitored the presence and abundance of other necrophagous and predaceous arthropods within the experimental buckets. These were categorized into eight taxa: Silphidae (carrion beetles), Scarabaeidae (scarab beetles), Carabidae (ground beetles), Staphylinidae (rove beetles), Diptera (flies), Stylommatophora (slugs), Oniscidae (woodlice), and Arachnida (spiders) (Appendix: Table S1) (Komdeur et al., 2013). We also recorded the presence or absence of fly maggots as a specific indicator of interspecific competition with flies.

During the assembly (initial colonization) and incubation (colonization outcome) phases (Figure 1), we monitored the fluid group dynamics of *N. vespilloides*. In a pilot trial, high densities of invertebrate scavengers (notably scarab beetles) in the study area significantly increased reproductive failure in *N. vespilloides*, disrupting experimental continuity (L. Ma and J. Komdeur, personal observation). To mitigate these negative effects and ensure the formation of stable breeding units, we sealed all group-level entry holes of the buckets, where two or more beetles of the same sex and at least one of the opposite sex were present, ensuring that the number of beetles either remained stable or did not increase further within two days. This approach prevented further colonization by late-arriving scavengers, and it limited formation of large groups exceeding 10 individuals, which are rare in nature and often lead to reproductive failure via scramble competition (Wilson & Fudge, 1984; Trumbo, 2016). Additionally, this exclusion did not restrict the ability of resident individuals to remain at or depart from the carcass (Trumbo & Fiore, 1994; Komdeur et al., 2013). We defined three distinct breeding types based on the individual presents during these two initial phases. We defined ‘group breeding’ as the probability of breeding as a group, where more than one individual of the same sex and/or at least one individual of the opposite sex present at the carcass for any duration of the breeding attempt. We note that the presence of individuals during the assembly or incubation phases does not inherently confirm egg-laying or communal care (Eggert & Müller, 1992; Müller et al., 2007). In contrast, ‘pair breeding’ referred to a pair of individuals (one female and one male) breeding together for each reproductive event, whereas ‘solitary breeding’ involved a single female breeding alone female. To quantify the social environment during the two phases, we used ‘group size’, defined as the maximum number of individuals recorded at the carcass within a defined group, and sex ratio, calculated as the number of males relative females at the time of peak group size.

During the assembly phase, burying beetles exhibit fluid group dynamics characterized by transient membership, where individuals freely join or depart the carcass (Figure 1). Although multiple beetles often collaborate to bury and process the carcass and may even co-breed on the shared resource, there still occurs intense intraspecific competition for dominance and carcass ownership (Ma et al., 2022, 2025a). While a group’s ability to efficiently secure a resource against intruders may lead to successful colonization (oviposition), social instability often persists into the incubation phase. At this stage, females compete for oviposition, with reproductive dominance typically skewed toward the largest (dominant) individuals.

Subordinate satellite males often attempt sneak matings before departing, while subordinate females may act as brood parasites (Eggert & Müller, 2011; Richardson et al., 2021). To evaluate how ecological and intrinsic factors influence these fluid dynamics and individual dispersal behaviours, we tracked the daily presence or absence of marked individuals recorded on the carcasses during the assembly and incubation phases. A beetle was classified as “staying” within the group if it remained within the bucket and “dispersing” if it was found in the dispersal trap (Appendix: Figure S1). This classification was applied to all individuals regardless of reproductive status or attempts (e.g., copulating and laying eggs), as some beetles are attracted to carcasses solely for foraging without engaging in reproduction (Eggert & Sakaluk, 2000; Eggert et al., 2008). Given that burying beetles typically transition from residency to dispersal within a narrow window (Müller et al., 1990; Eggert & Müller, 1992), we recorded these stay or dispersal events daily to capture the exact timing of departure. In addition, as the provisioning phase (development) begins with larval hatching, the social structure undergoes a critical transition toward more stable associations. During the period, intraspecific dynamics shift from early-stage competition to either cooperative or solitary parental care. To capture this behavioural shift, we also recorded individual dispersal events during the provisioning phase.

To evaluate how group living influences colonization and reproductive success, we recorded several indicators: oviposition success (the presence or absence of eggs produced around carcasses), hatching success (carcasses with hatched larvae present or not), and brood success (whether larvae were well-developed and dispersed from the carcass) (Trumbo & Fiore, 1994; Chan et al., 2019). Oviposition success served as the primary marker for successful colonization, representing the group’s ability to secure the resource against competitors (Shen et al., 2017). Successful colonization confirms that the beetles not only successfully defended the carcass but also initiated the physiological transition to reproduction (egg-laying). To minimize interference with parental care and larval development, we suspended internal carcass inspections once early hatched larvae were observed on the carcass. The duration of the larval development period was estimated based on established life-history data for this species (Eggert & Müller, 1992; Scott, 1998; Potticary et al., 2024). Inspections resumed only after all surviving larvae had reached the dispersal stage. Additionally, at the larval dispersal, as other measures for reproductive success of each group, we noted brood size (total number of larvae present), brood weight (weight of total larvae), and mean larval weight (brood weight divided by brood size).

### Statistical analyses

All analyses were performed in R version 4.5.1 (R core Team, 2025), loaded with packages: *car* (v3.1-3), *DHARMa* (v0.4.7)*, emmeans* (v1.11.2-8), *lme4* (v1.1-37), *MASS* (v7.3-65), *multcomp* (v1.4-28)(Bates et al., 2015). Data visualization was conducted using *ggplot2* (v3.5.2). For each analysis, the best fitting model was selected based on Akaike’s information criterion, using the stepAIC function (package “ *MASS*”) (Venables & Ripley, 2002) or the stepwise selection function (“drop1()”, package “ *lme4*”). Final model selection was based on the lowest AIC value and acceptable diagnostic performance. Model fits were evaluated using the *simulateResiduals* function (package “*DHARMa*”) to assess residual distributions and overall model adequacy (Hartig et al., 2024). Likelihood ratios tests for the fixed effects were performed using the *Anova* function in the ‘*car*’ package (Fox & Weisberg, 2020). The *post hoc* comparisons for interaction terms were performed using the ‘*emmean*s’ package (Lenth, 2023). All statistical results and terms for each final models were reported in the supplementary materials.

To examine the ecological effects on carcass discovery by *N. vespilloides*, using generalized linear models (GLMs) with a binomial or Poisson error distribution, we analysed the probability of carcass discovery (yes/no), discovery latency (the time from carcass placement to the arrival of the first burying beetle; 24h, 48h, ≥72h), and initial colonization density (the number of beetles present in buckets and dispersal-traps on the first 24 hours of discovery). The models included carcass size, reproductive season (late-spring/early-summer vs. late-summer vs autumn) or discovery time, number of interspecific intruders, and the presence of fly maggots (yes/no) as potentially explanatory variables.

To investigate how ecological and intrinsic factors affect the dispersal behaviour of beetles and fluid group dynamics, we analyzed whether an individual stayed in a group or dispersed, using (generalized) linear mixed models ((G)LMM, function “glmer()”, package “*lme4*”) with a binomial error distribution (Bates et al., 2015). Analyses were partitioned into two periods: before larvae-hatching (assembly and incubation phases) and after larvae-hatching (provisioning phase). This distinction accounts for the critical transition from unstable social structures to more stabilized parental associations (Müller et al., 2007; Royle & Hopwood, 2017; Liu et al., 2020b). Furthermore, we constructed two separate models to account for both absolute body size (which can influence individual resource use) and relative size (which is associated with individual competitive ability) (Hopwood et al., 2015, 2016), as one explanatory variable. Absolute body size was directly included, while relative body size was calculated as the difference between the focal individual’s size and the size of the largest individual in the bucket (relative size = size _focal individual_ - size _largest individual that stayed in the group_). Both models included carcass size, the presence of fly maggots, a measure of interspecific competition from other interspecific intruders, and the number and sex of beetles as explanatory variables in both analyses, with bucket identity (year and season) as a random effect. To reduce dimensionality and simplify the competition variables, we conducted principal component analyses (PCA, function “prcomp()”, package “ *stats*”) to obtain a measure for interspecific competition pressure. PCA was based on the number of carrion beetles, scarab beetles, ground beetles, and slugs found in each bucket before larvae hatching. The principal component scores (PC1), which explained 29.5% to 31.6% of the variation, were used in the analyses and primarily captured variation in interspecific competition (Appendix: Figure S2).

To assess the colonization and reproductive success of group breeding, we first ran GLMMs with a binomial error distribution to compare oviposition success (yes/no), hatching success and brood success, between group and non-group breeding. Next, using LMMs with a Gaussian error distribution, we analyzed brood size and weight and mean larval weight across all successful reproductive events. To evaluate reproductive success at the individual level, we ran LMMs to examine *per capita* and per female brood size and weight, calculated by dividing brood size and weight by the number of beetles or females present (Komdeur et al., 2013; Shen et al., 2017; Liu et al., 2020a; Chen et al., 2025). In these LMM analyses, carcass size, breeding group (group vs non-group breeding), or breeding type (group vs pair vs solitary breeding), and their interactions were included as explanatory variables. The presence of fly maggots was excluded from these analyses, as no larvae survived until dispersal when maggots were present on the carcass. To further explore the effects of group size and composition on reproductive success of groups, we conducted additional GLMMs or LMMs, using carcass size, presence of fly maggots, number of individuals (or number of females and males) present in the group and their interactions as explanatory variables. Finally, to determine whether carcass size and group breeding interact to influence carcass usurpation by fly maggots, we ran GLMMs with a binomial error distribution to analyse the presence of fly maggots on the carcass (yes/no) for failed and successful breeding groups at the different stages of breeding cycle. We included carcass size, breeding group, reproductive success (failed vs successful; including eggs produced around carcass or not, carcasses with hatched larvae present or not and carcasses with dispersing-larvae or not), breeding stage (egg-laying vs larvae-hatching vs larvae-dispersing) and their interaction(s) as explanatory variables.

Structure equation modelling (SEM) is a multivariate regression approach used to reveal both linear and nonlinear causal relationships among the variables of interests (Shipley, 2002; Grace et al., 2012; Lee & Song, 2012). The SEM method consists of analysing various biologically plausible hypotheses about how a response variable, such as social environment within groups, is caused by some measured variables, such as group size, as well as by some latent variables that cannot be directly measured. To evaluate how ecological and social environments, along with individual intrinsic factors, affect the formation of group breeding and the associated individual behaviours, we ran one-sample, three-level SEMs using the R package “*lavaan*” (v0.6-19) (Rosseel, 2012), following results from the preliminary multiple mixed-effects modelling analyses. In the SEM models, one observed exogenous variable (carcass size), one exogenous latent variable (interspecific competition) and two endogenous latent variables (social environment within groups and individual behaviour) were included. The interspecific competition quantified the competitive pressure from interspecific individuals, measured by the presence of number of other necrophagous and predaceous arthropod species present in the buckets. All species were categorized described as above in the methodology. The social environment within groups referred to as the level of direct and indirect interactions among beetle individuals within the same group, measured by group size (number of beetle individuals), sex ratio (male/female) and breeding timing (larvae hatched or not). The individual behaviour quantified an individual’s dispersal behaviour, which was measured by an individual’s stay or leave within groups over time. Based on our knowledge of the ecology system of beetles, we added biologically plausible paths suggested by Shipley’s test of D-separation (Shipley, 2009). We then extracted coefficients from the final SEM and corrected p-values for multiple comparisons using the Benjamini-Hochberg procedure (Smith & Cribbie, 2013).

## Results

### Impact of ecological factors on carcass discovery

Of the 259 mouse carcasses deployed in the study area, 80.3% (208 out of 259 trials) were successfully discovered by the burying beetle *N. vespilloides*. The probability of discovery was positively correlated with carcass size (mean weight ± SE of carcasses discovered vs not discovered: 21.71 ± 1.09 vs. 17.73 ± 0.97 g; Appendix: Figure S3A; Table S2). Conversely, discovery likelihood significantly decreased with the increasing abundance of interspecific competitors, specifically Scarabaeidae and other carrion beetles (Appendix: Table S2). The mean discovery latency for *N. vespilloides* was 53.28 ± 1.29 hours (Appendix: Table S2). While the discovery latency was not influenced by carcass size, it varied by season, with carcasses being located significantly faster in late-spring/early-summer and late-summer compared to autumn (Appendix: Table S2). Initial colonization intensity was both carcass size- and time-dependent (Appendix: Figure S3B, C; Table S2). Within 24 hours of discovery, an average of 3.70 ± 0.32 beetles were observed on a carcass, with larger carcasses attracting higher initial densities (Table S2). Fewer beetles were observed on carcasses discovered within the first 24 hours compared to those found at 48 hours or later (mean number ± SE of individuals at 24h = 1.73 ± 0.17; mean at 48h = 4.46 ± 0.60; mean at and after 72h = 4.20 ± 0.69; *χ^2^*_3_ = 7.25, *p* < 0.001; Appendix: Figure S3C; Table S2).

### Ecological and intrinsic factors affecting an individual’s stay within groups

The social structures of burying beetle groups exhibited a pronounced shift in stability following the transition to larval hatching. Before larvae-hatching (the assembly and incubation phases), group dynamics were highly fluid; however, associations stabilized significantly after larvae-hatching (the provisioning phase) as the focus shifted toward parental investment (Figure 1) (Capodeanu-Nägler et al., 2016; Royle & Hopwood, 2017). Our study showed that an individual’s stay within groups was significantly influenced by ecological and intrinsic factors, but not by their interactions before and after larvae hatching (Table 2). During the assembly and incubation phases (i.e. before larvae-hatching), beetle individuals were more likely to stay on larger carcasses (Figure 2A; Table 2). Also, they tended to remain on the carcass when fly maggots were absent (Figure 1B; Table 2) and when more conspecifics were present (*χ^2^*_1_ = 12.49, *p* < 0.001; Figure 2C; Table 2). During these initial unstable breeding phases, smaller individuals were more likely to stay on the carcass compared to larger ones (Figure 3A; Table 2), and beetles were more likely to remain when their relative size within the group was smaller (Figure 3B; Table 2). In contrast, later in the breeding cycle, at the provisioning phase, the dispersal probability of beetles was not influenced by the number of beetles present or by carcass usurpation by fly maggots (Table 2). However, larger individuals were more likely to remain on the carcass after larvae-hatching (Figure 3A; Table 2), while the likelihood of an individual staying within a group was not associated with its relative body size (Table 2).

**Figure 2.**
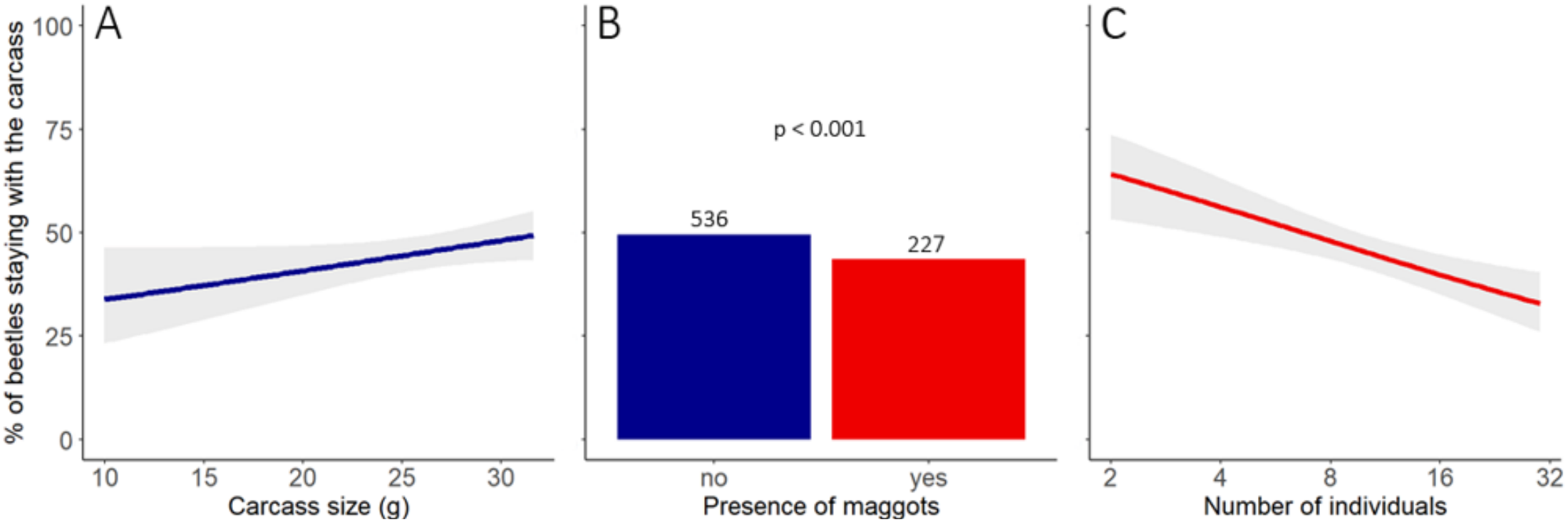
Effects of **(A)** carcass size, **(B)** the presence of fly maggots, and **(C)** number of *N. vespilloides* individuals already present on the carcass on the likelihood that individuals stayed with the carcass during the assembly and incubation phases (before larvae-hatching). (A) Individuals were significantly more likely to stay on larger carcasses [*N* = 759; logit (*p*) = 1.29+0.05 × (carcass size); R^2^ = 0.017; *χ^2^* = 6.74, *P* = 0.01]. **(B)** The presence of fly maggots significantly increased dispersal probability (*χ^2^* = 10.46, *P* = 0.001). Sample sizes are indicated above the bar graphs. **(C)** The probability of staying decreased as the number of beetles already present on the carcass increased [*N* = 574; logit (*p*) =–0.88–0.02 × (number of individuals); R^2^ = 0.004; *χ^2^* = 14.96, *P* < 0.001]. (for statistical analyses, see Table 2).

**Figure 3.**
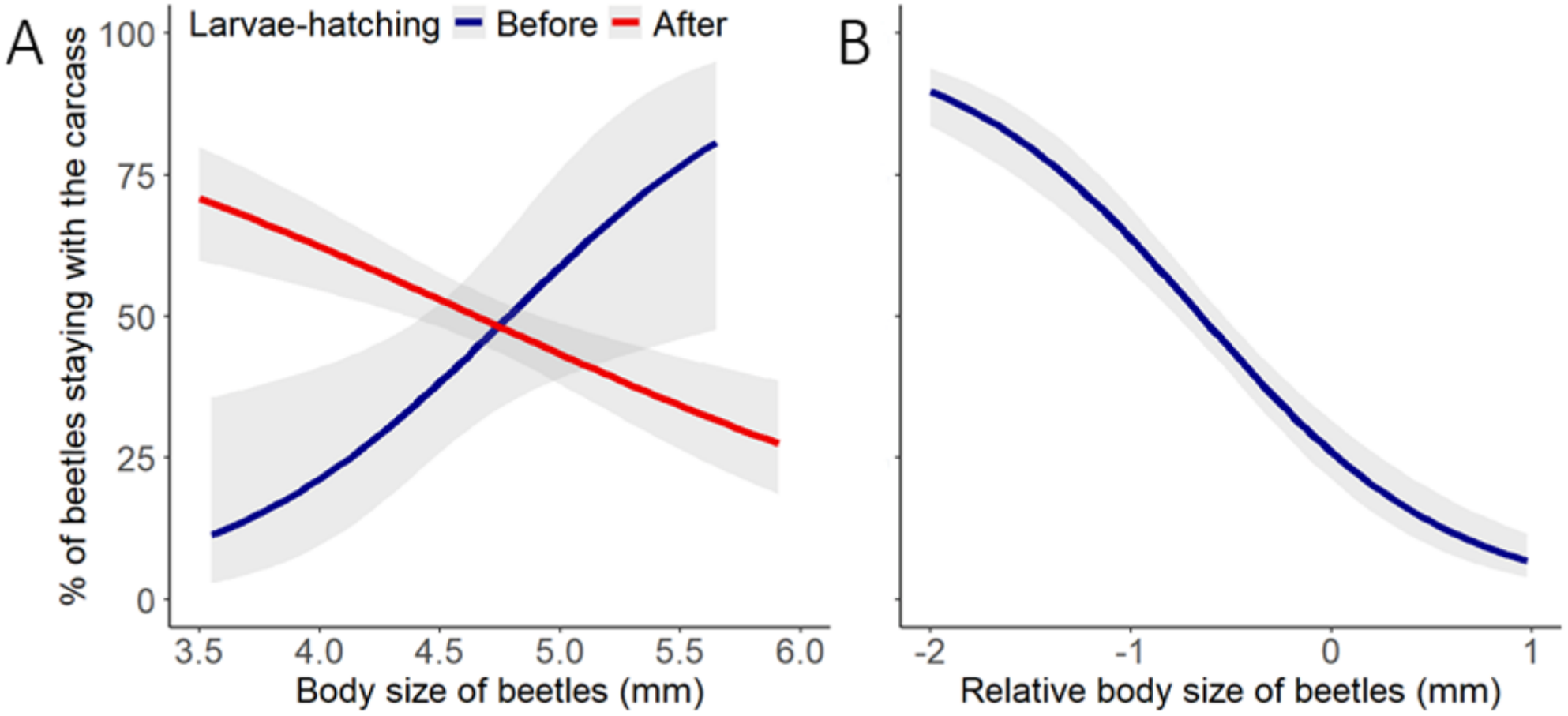
The effects of **(A)** absolute body size and **(B)** relative body size of *N. vespilloides* on the likelihood that individuals stayed with the carcass during the assembly and incubation phases (before larvae-hatching) and the provisioning phase (after larvae-hatching). **(A)** Before larvae-hatching (*N* = 759; blue line), smaller individuals were significantly more likely to stay on the carcass [logit (*p*) = 1.29–0.51 × (absolute size); R^2^ = 0.013; *χ^2^* = 9.26, *P* = 0.002], however, after larvae-hatching (*N* = 57; red line), larger individuals significantly were more likely to stay [logit (*p*) = –8.73+1.60 × (absolute size); R^2^ = 0.086; *χ^2^* = 5.65, *P* = 0.02]. **(B)** Before larvae-hatching (*N* = 574; blue line), individuals that were larger relative to other group members were significantly more likely to disperse from the carcass [logit (*p*) = –0.88–1.69 × (relative size); R^2^ = 0.193; *χ^2^* = 73.18, *P* < 0.001]. In Fig. A and B, the graph shows the logistic regression with the default 95% confidence region of raw values before and after larvae-hatching. (for statistical analyses, see Table 2).

**Table 2.**
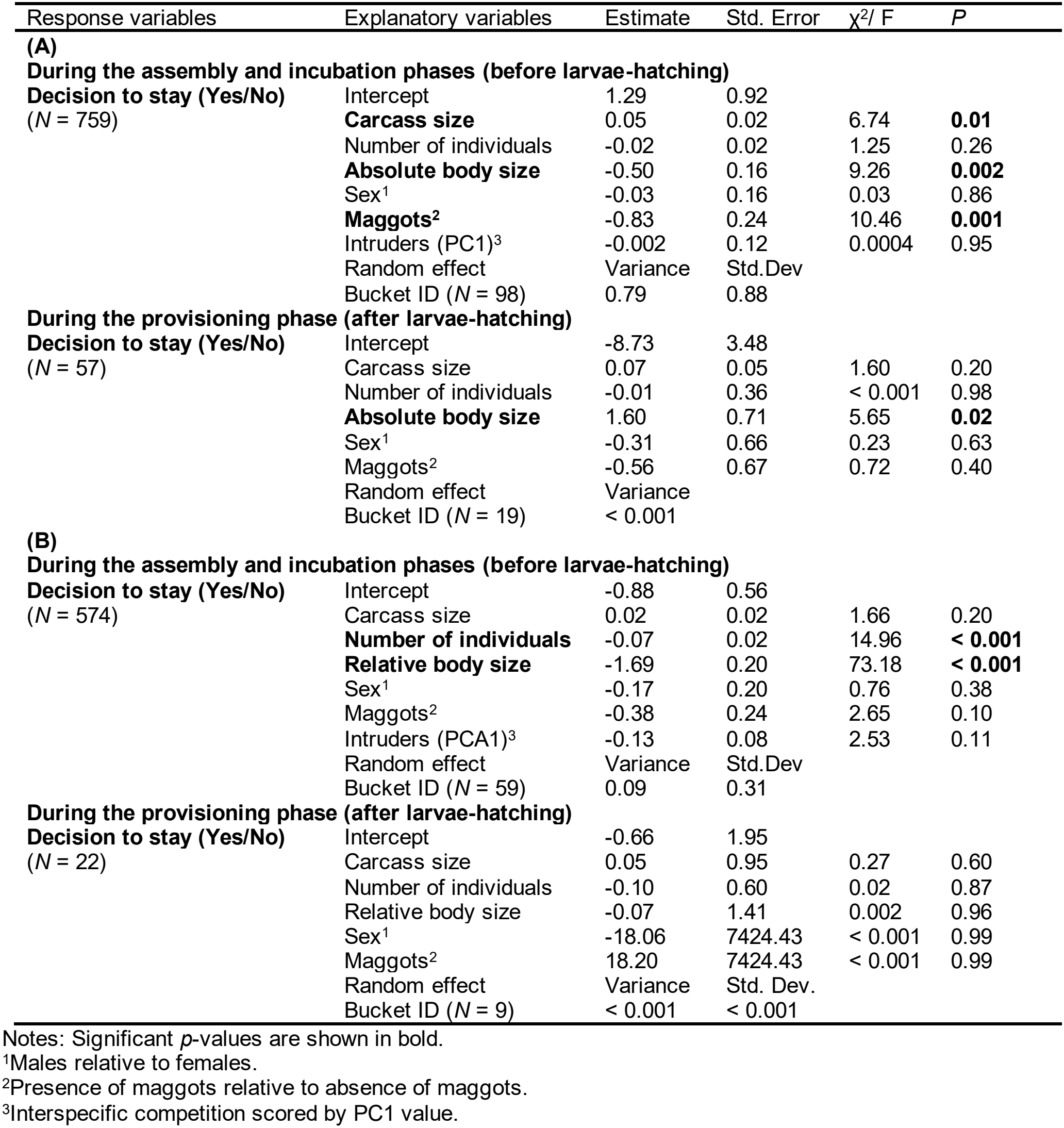
Model summary examining the effects on individual dispersal behaviour (individual stay in a group or disperse) at the different stages of the burying beetle’s breeding cycle.

### Occurrence of group breeding and the resultant benefits

Group breeding was common in the study population, occurring on 66.67% of carcasses where group breeding was observed (66 out of 99 trials). On average, these groups comprised 3.95 ± 0.32 individuals (range of group size: 1–18), with sex variation in group composition (mean number of males ± SE = 1.64 ± 0.20; of females ± SE = 2.31 ± 0.16; mean sex ratio (male /male + female) in groups ± SE = 33.46 ± 2.37 %, range: 0–75%; Appendix: Figure S4A, B). Group breeding was more likely to occur on larger carcasses (Fig. 4A; Appendix: Table S3-A). However, the occurrence of group breeding was not significantly influenced by interspecific competition, such as the presence of fly maggots and scarab beetles, and its interaction with carcass size (Appendix: Table S3-B).

**Figure 4.**
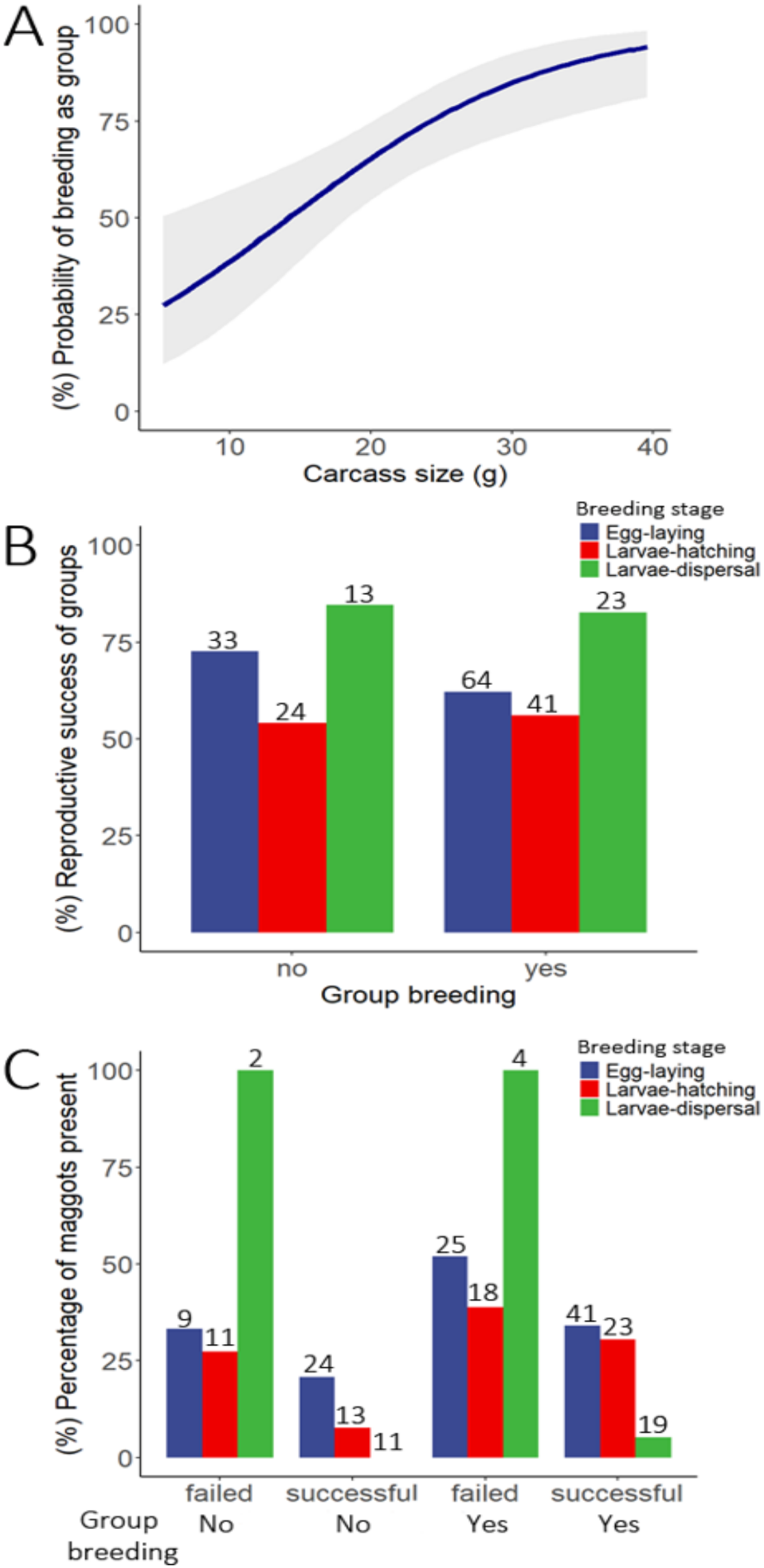
**(A)** Relationship between carcass size and the probability of breeding as a group (group breeding). (%) Probability of breeding as group: the percentage of all carcasses that are occupied by more than one beetle of the same sex and/or at least one beetle of the other sex; Group breeding more frequently occurred on larger carcasses [*N = 98*; logit (*p*) =–1.64+0.12×(carcass size); R^2^ = 0.143; *χ^2^* = 13.31, *P* < 0.001]. **(B)** Comparative reproductive success across different breeding stages for group breeding and non-group breeding events (including pair and solitary breeding). (%) Reproductive success of groups: the percentage of all carcasses in which successful reproduction was observed at different stages. No significant differences were observed between group and non-group breeding events regarding egg-laying (*χ^2^* = 0.08, *P* = 0.76) or larvae-hatching success (*χ^2^* = 0.02, *P* = 0.89). **(C)** Percentages of buckets with fly maggots present in either failed or successful group breeding and non-group breeding events across three stages (egg-laying, larvae-hatching, and larvae-dispersal). Group breeding events (*N* = 66) experienced a significantly higher percentage of maggots presence compared to non-group breeding events (*N* = 33; *χ^2^*= 8.38, *P* = 0.004). While reproductive success was significantly higher on carcasses without maggots usurpation (*χ^2^* = 4.44, *P* = 0.04), the rate of usurpation remained comparable across breeding stages (*χ^2^* = 5.17, *P* = 0.08) and was not influenced by the interaction between reproductive success and breeding stage (*χ^2^* = 0.12, *P* = 0.94). In Fig. B and C, sample sizes are shown above the bar graphs. (for statistical analyses, see Table S3)

We found no differences in the likelihood of successful colonization (oviposition success) and reproduction (hatching and brood success), between group and non-group breeding (including pair and solitary breeding) scenarios (Fig. 4B; Appendix: Table S3-B). Similarly, the likelihood was comparable between pair and solitary breeding (Appendix: Figure S5; Table S4-B). Group size, as well as the number of females and males within the group, did not affect the reproductive success (Appendix: Table S4-C). The presence of fly maggots was negatively associated with brood success, while neither carcass size nor the presence of maggots had a significant effect on oviposition success or hatching success (Appendix: Table S3-B). Carcass usurpation by fly maggots was more common in group breeding scenarios compared to non-group breeding (*χ^2^* = 8.54, *p* = 0.003; Appendix: Table S3-B). Regardless of the breeding group type, the percentage of carcass usurpation by fly maggots was lower in successful breeding events than in failed ones (*χ^2^*= 11.64, *p* < 0.001; Appendix: Table S3-B), whereas this percentage was similar across different reproductive stages in both successful and failed breeding events (Figure 4C; Appendix: Table S3-B).

We found significant interactive effects between carcass size and group breeding on brood size and weight at larval dispersal, but not on mean larval weight (Figure 5; Appendix: Table S3-C). On smaller carcasses, group breeding produced substantially smaller and lighter broods compared to non-group breeding. In contrast, on larger carcasses, group breeding resulted in greater reproductive success, such as larger and heavier broods, compared to non-group breeding (Figure 5; Appendix: Table S3-C). At the larval dispersal, *per capita* reproductive success was not influenced by carcass size (*χ^2^*= 1.20, *p* = 0.29), but the number of larvae produced per capita was significantly lower in group breeding scenarios compared to non-group breeding (*χ^2^* = 4.73, *p* = 0.04; Appendix: Table S3-D). Despite these differences, reproductive success per female was not significantly affected by carcass size and group breeding (Appendix: Table S3-D). Furthermore, while the reproductive success of groups was not influenced by group size and the number of females and males, it was significantly affected by the interaction between the numbers of females and males (Appendix: Table S4).

**Figure 5.**
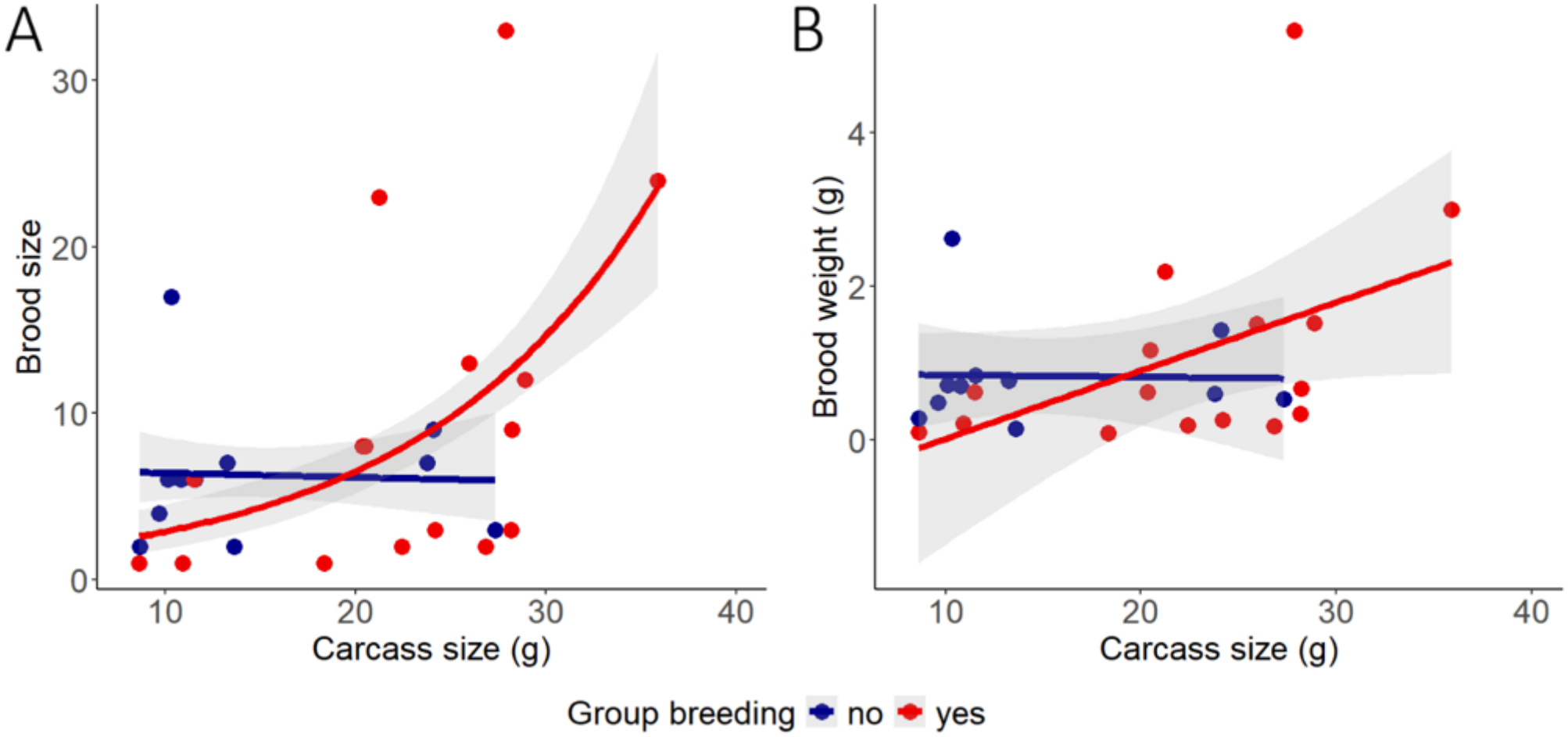
The relationship between carcass size and **(A)** brood size, and **(B)** brood weight in group breeding (*N* = 16, red dots and lines) and non-group breeding in the burying beetles *N. vespilloides* (*N* = 11, blue dots and lines). Brood size (total number of larvae) and brood weight (weight of total larvae) of groups were measured when larvae dispersed. **(A)** In group breeding events, brood size increased significantly with carcass size [ ln(brood size) = 1.23+0.04 × (carcass size); R^2^ = 0.104; *χ^2^* = 5.94, *P* = 0.01]. Conversely, in non-group breeding, brood size showed a significant negative correlation with carcass size [ ln(brood size) = 2.71 –0.06 × (carcass size); R^2^ = 0.222; χ^2^ = 4.95, P = 0.03]. **(B)** In non-group breeding, brood weight was significantly influenced by carcass size, with lighter broods on larger carcasses [(brood weight) = 2.13 – 0.08 × (carcass size); R^2^ = 0.156; *χ^2^* = 17.68, *P* < 0.001]. However, no significant relationship between carcass size and brood weight in group breeding events [(brood weight) = 0.36 + 0.04 × (carcass size); R^2^ = 0.06; *χ^2^* = 1.96, *P* = 0.16]. (for statistical analyses, see Table S3)

### Ecologically mediated effects on social environments and individual behaviour within groups

The SEM analysis revealed both direct and indirect associations between ecological environments (such as carcass size and interspecific competition), and social environments (such as intraspecific competition, group size and sex ratio) and behaviour of individuals within groups (Figure 6). Specifically, carcass size showed positive associations with pressure of interspecific competition, social environment, and individual behaviour within groups (Figure 6). The pressures of interspecific competition were negatively associated with group formation, but positively associated with individual behaviour. Conversely, social environments within groups were negatively related to individual behaviour. However, incorporating these causal relationships in the SEM did not affect the conclusions from the individual models.

**Figure 6.**
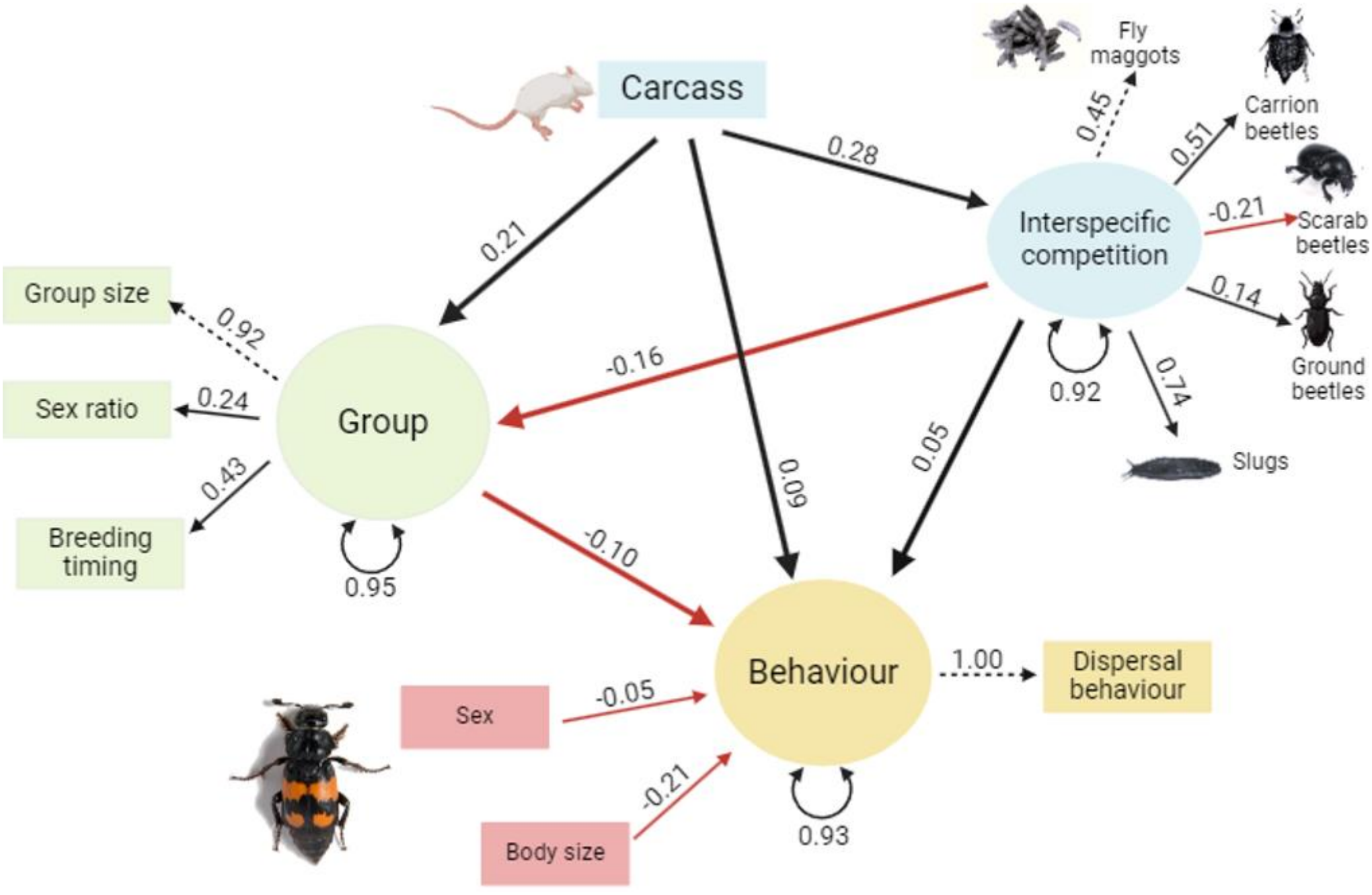
Path diagram showing the final structural equation model of the direct and indirect interactions between ecological variables, social environments within groups and individual behaviour in the burying beetle *N. vespilloides*. Circles represent the latent variables (“Interspecific competition” = competitive pressure from interspecific intruders, “Group” = social environments within groups, and “Behaviour” = an individual’s behaviour to remain with groups or disperse from groups), while rectangles represent observed variables and fixed covariates. To highlight the relationship between observed and latent variables, we colored variables related to ecological environments in blue, to social environments within groups and group dynamics in green, to behaviour of individuals involved in yellow, and to individual intrinsic states in red. Values of the standardized coefficients are given for each relationship, and significant relationships after correcting for multiple comparisons are denoted by solid black lines. Black and red lines represent the positive and negative relationship between variables, respectively. Illustrations created at BioRender.com.

## Discussion

Our study on the burying beetles *N. vespilloides* elucidates the critical role of ecological factors, interacting with individual intrinsic traits, in influencing group breeding dynamics and their associated fitness outcomes. First, our study indicated that ecological factors, particularly carcass size and interspecific competition, play a crucial role in determining carcass discovery and occupation by burying beetles. Larger carcasses were more likely to be discovered, while increased interspecific competition reduced the chances of successful carcass discovery. Second, our results demonstrate that both ecological variables and individual intrinsic traits (sex, body size and relative size) collectively affect group dynamics and individual behaviour at the different phases of breeding cycle. During the assembly and incubation phases (before larvae-hatching), beetles tended to remain in groups when resources were abundant and inter- or intra-specific competition was low. At these initial unstable stages, the decision to stay or leave a group was also influenced by intrinsic factors. Specifically, larger individuals were more likely to leave groups before larvae hatched but remained with their broods afterward, while smaller beetles relative other group members were more inclined to remain during these stages. This suggests the role of size-related social dynamics in shaping individual behaviour within the group (Scott, 1998; Boscolo et al., 2011; Hopwood et al., 2016). Third, group breeding among burying beetles was more frequent on larger carcasses. While group breeding resulted in greater overall reproduction, with larger and heavier broods at larval dispersal, other measures of colonization and reproductive success, such as oviposition and brood success, were similar between group and non-group breeding. However, individuals breeding in groups had lower per capita number of larvae compared to those breeding in pairs or alone, suggesting reproductive costs of group breeding. These findings support the ecological constraints hypothesis (Trumbo & Wilson, 1993; Hatchwell & Komdeur, 2000; Liu et al., 2020a; Chen et al., 2025), suggesting that abundant resources facilitate group breeding, whereas limited resources and intense interspecific competition largely impose constraints on solitary breeding (Trumbo & Wilson, 1993; Sun et al., 2014; Liu et al., 2020a). Contrary to our expectations, our results do not support the hypothesis that group breeding confers mutualistic benefits through joint defense of carcasses against interspecific intruders, such as fly maggots (Komdeur et al., 2013; Liu et al., 2020a; Ma et al., 2025a). Finally, our SEM analysis globally revealed both direct and indirect relationships among variables related to ecological and social environments, providing insights into how these variables collectively shape group breeding and individual behaviours within these social contexts.

### Effects of ecological and intrinsic factors on carcass discovery and group breeding

#### (a) Ecological factors

Our study reveals the significant influence of ecological environments on group formation and dynamics in burying beetles through conspecific aggregation. Our findings showed that carcass size significantly increased the probability of resource discovery, whereas interspecific competition was negatively associated with successful resource discovery, aligning with previous research on burying beetles (Trumbo, 1992; Trumbo & Fiore, 1994; Scott, 1998; Müller et al., 2007). Several factors, including ambient temperature (Trumbo & Fiore, 1994; Trumbo, 2016; Liu et al., 2020), decay stage of the carcass (Kalinová et al., 2009; Hoermann et al., 2016), population density and the reproductive status of the individual (Trumbo & Fiore, 1994; Scott, 1998; Royle & Hopwood, 2017), also affect carcass discovery by burying beetles (Hopwood et al., 2014; Royle & Hopwood, 2017). Larger carcasses are particularly attractive to scavengers, including burying beetles (Trumbo, 1992, 2016; Scott, 1998; Kalinová et al., 2009), due to a higher emission of sulphur-containing volatile compounds (Beeler et al., 1999; Hoermann et al., 2016). However, these larger carcasses also attract more early scavengers, such as flies and other silphids, leading to a higher likelihood of failure in resource discovery and occupation (Chen et al., 2020). Once a suitable carcass is located and secured, male beetles often release sex pheromones to attract additional conspecifics from a distance (Walling et al., 2009; Hoermann et al., 2016; Trumbo, 2016). This pheromonal signaling communicates resource quality and abundance, promoting conspecific aggregation and more complex social interactions on larger carcasses (Müller et al., 2007; Hoermann et al., 2016). Our results demonstrate how ecological conditions influence fluid group dynamics and individual dispersal behaviour, regarding individual decision to remain within groups. During the assembly and incubation phases (before larvae hatching), beetles are more likely to stay within groups if the carcass is larger or not heavily infested by fly maggots. In contrast, individuals tend to leave groups when intraspecific competition is high. We suggest that an individual’s decision to stay within a group is primarily driven by potential reproductive benefits, as larger carcasses provide more resources for breeders (Eggert & Sakaluk, 1995; Komdeur et al., 2013; Liu et al., 2020a). However, when a carcass is heavily usurped by fly maggots or conspecifics, the cost of securing the resource may outweigh the benefits (Wilson & Fudge, 1984; Creel & Waser, 1994; Sun et al., 2014; Liu et al., 2020a). In such cases, beetles may shift their behavioural strategy rapidly, opting to feed on the carcass instead of reproducing on it (Scott, 1994; Eggert & Sakaluk, 2000). Due to intense competition for both carcasses and reproductive opportunities, individuals often leave the group in search of new and less contested resources (Hopwood et al., 2014; Royle & Hopwood, 2017).

#### (b) Intrinsic factors

Our study reveals that an individual’s decision to remain with a carcass is influenced by both its own body size and its relative size compared to other group members, with this effect varying across the stages of breeding cycle. During the assembly and incubation phases, larger beetles are more likely to leave the carcass when inter- and intra-specific competition is high. However, during the provisioning phase, larger beetles tend to stay with the carcass and their brood. These behavioural differences suggest size-dependent specialization in resource use (Bergmüller & Taborsky, 2010; Hopwood et al., 2014). Larger individuals, possessing greater resource-holding potential, may reject very small and highly contested large carcasses, thus preferring to breed independently (Ward et al., 2009; Royle & Hopwood, 2017). In contrast, smaller individuals, who are less selective about carcass size, may become more social and benefit from group breeding and resource sharing (Scott, 1994; Eggert & Müller, 2000; Ward et al., 2009; Bergmüller & Taborsky, 2010; Hopwood et al., 2015). Consistent with previous studies, our results suggest that variation in body size affects social interactions and group dynamics. During the assembly and incubation phases, beetles exhibit fluid group dynamics and transient membership. At these initial unstable stages, larger beetles, with superior competitive abilities, favor independent breeding to avoid the costs associated with social interactions, while smaller beetles that face higher costs of independent breeding may adopt a more social strategy (Müller et al., 2007; Hopwood et al., 2015, 2016). This size-based niche specialization probably leads to variation in dispersal behaviour and resource use, such as selecting specific carcass sizes for breeding, thus reducing intraspecific competition for both resources and reproductive opportunities (Trumbo, 1994; Bergmüller & Taborsky, 2010; Hopwood et al., 2014; Hsu et al., 2024).

Our study highlights the intricate interplay between individual intrinsic traits and social environments in shaping individual behaviour within groups. Specifically, our results showed that an individual’s decision to remain within a group is influenced by its relative size compared to other group members. Larger beetles may face a higher risk of being expelled, as their greater competitive ability poses a threat to the focal or dominant members (Scott, 1998; Boscolo et al., 2011; Hopwood et al., 2016). While dominant individuals often monopolize resources, evicting competitors and suppressing their reproduction can be costly (Eggert & Müller, 1992). To mitigate these costs and maintain group stability, dominant individuals are more likely to tolerate smaller group members and expel larger ones, thus minimizing conflicts within the group (Eggert & Sakaluk, 2000; Komdeur et al., 2013; Liu et al., 2020b). Further research on how individual intrinsic factors, such as body size, influence group dynamics and the behaviour of group members should be conducted.

### Immediate benefits and costs of group breeding

Our results provide experimental evidence that group breeding in burying beetles is more common on larger carcasses, although it does not necessarily confer reproductive advantages at both the group and individual levels. We found comparable colonization and reproductive success of groups, such as oviposition and brood success, between group and non-group breeding. These findings align with prior research, which has found no significant reproductive benefits of group breeding over both pair and solitary breeding in burying beetles (Trumbo, 1992, 2016; Trumbo & Wilson, 1993; Trumbo & Fiore, 1994; Eggert & Müller, 2000, 2011; Sun et al., 2014). Despite group breeding producing larger and heavier broods at larval dispersal, the *per capita* reproductive success for individuals was lower than for those breeding in pairs or alone. This indicates that within groups, both dominant and subordinate individuals experience reproductive costs due to limited resources and skewed reproductive allocation (Eggert & Müller, 2000; Sun et al., 2014; Liu et al., 2020b; Ma et al., 2022). In group breeding, reproductive allocation among individuals is strongly influenced by carcass size (Eggert & Müller, 1992; Ma et al., 2025b). Smaller carcasses often result in more unequal reproductive allocation, while larger carcasses allow for more equitable distribution of resources. These results suggest that benefits of group breeding at the individual level may be counterbalanced by the greater group-level advantages (Shen et al., 2017). Our findings support the ecological constraints hypothesis, which emphasizes that limited resources and intense competition promote group breeding when independent breeding is costly (Scott, 1997; Hatchwell & Komdeur, 2000; Groenewoud et al., 2016; Liu et al., 2020a; b). When independent breeding is heavily constrained by intense inter- and intra-specific competition, such as pressure from fly maggots (Liu et al., 2020a; b), abundant resources and joining in a group may provide more opportunities for both foraging and reproduction (Eggert & Müller, 1992; Eggert & Sakaluk, 2000; Gilchrist et al., 2004; Hodge et al., 2011). However, group breeding does not necessarily have enhanced reproductive benefits, representing a “best-of-a-bad-job” strategy, wherein individuals only do so if they would otherwise not achieve any reproductive success (Quinn et al., 2012; Komdeur et al., 2013; Sun et al., 2014; Riehl & Strong, 2019; Liu et al., 2020a; Ma et al., 2022, 2025b). When the energetic or reproductive costs of excluding others exceed the costs of sharing resources and reproduction, mutual tolerance emerges as an evolutionarily stable strategy (Komdeur et al., 2013; Liu et al., 2020b; Riehl, 2021). The transition from overt conflict to stable tolerance is a hallmark of group breeding across diverse across taxa (Riehl & Strong, 2019; Pitera et al., 2021). In the joint-laying pukeko (*Porpyrio porphyrio melanotus*), for instance, females tolerate eggs laid by co-breeders because the high risk of brood desertion or total nest failure outweighs the benefits of monopolizing maternity (Quinn et al., 2012). In many other social species, this tolerance may function as a social exchange (often described as the “pay-to-stay” model), where dominant individuals allow subordinates to remain on a resource and may concede a small share of reproduction to ensure the subordinates remain to assist with foraging and defense (Kingma et al., 2014; Taborsky et al., 2016; Grinsted & Field, 2017). Our study does not find evidence for the ‘mutualistic benefits hypothesis’, which states that group breeding enhances the defense of carcasses against interspecific competitors, such as fly maggots (Eggert & Müller, 2000; Sun et al., 2014). We observed no significant difference in colonization and reproductive success between group and non-group breeding in the presence or absence of fly maggots. Carcass usurpation by fly maggots was similar in both breeding scenarios. These findings align with previous studies on group defense and reproduction in burying beetles (Trumbo & Fiore, 1994; Eggert & Müller, 2000; Komdeur et al., 2013; Trumbo, 2016). The defensive efficacy of group or resource is often outweighed by external variables such as resource discovery time and population density (Trumbo & Wilson, 1993; Trumbo, 2016). When a resource is at high risk of usurpation, individuals may prioritize their own self-maintenance benefits by feeding on the carcass rather than engaging in collective defense (Eggert & Müller, 1992; Sun et al., 2014). In contrast to our findings, many social species derive significant mutualistic fitness gains, as group formation generates additive, group-level advantages that are fundamentally unavailable to solitary individuals (Field & Leadbeater, 2016; Grinsted & Field, 2017). For instance, in various social wasps, co-foundress groups exhibit enhanced colony survival, and larger groups are significantly more effective at both raiding neighboring nests and defending against conspecific rivals (Grinsted & Field, 2017). Similarly, among African lions (*Panthera leo*), groups of lionesses provide critical defensive advantage against infanticide by nomadic males, a collective advantage that solitary mothers rarely achieve alone (Heinsohn & Packer, 1995; Packer, 2026). Therefore, our findings suggest that group breeding may not necessarily provide enhanced benefits of resource defense in this species. Our study partially supports the ‘mutual tolerance hypothesis’, which suggests that group members may tolerate each other because no individual can completely control the others and social conflict is high. This dynamic is particularly evident on larger carcasses, where the potential reproductive benefits of sharing resources may outweigh the costs of expelling rivals (Trumbo, 1992; Eggert & Müller, 2000; Komdeur et al., 2013; Richardson & Smiseth, 2020).

### Causal relationships between ecological, social and intrinsic factors in facilitating group breeding

Our SEM analysis further supports the conclusion that group breeding among conspecifics is collectively driven by ecological and intrinsic factors. First, the SEM analysis confirms the direct effect of ecological environments on group breeding, which is consistent with the findings from our GLM/(G)LMM results. Resource availability, primarily indicated by carcass size, has a positive impact on social interactions within breeding groups. However, interspecific competition, modelled as a latent exogenous variable, negatively impacts the social environment. Second, the SEM analysis demonstrates the direct role of both ecological and social environments in shaping individual behaviour. Specifically, the ecological environment, quantified by carcass availability and interspecific competition, had a positive effect on individual dispersal behaviour, whereas the effect of the social environments on individual behaviour is negative. In the SEM analysis, the social environment within groups represents a complex social interaction among group members, which is differentially contributed by measured variables of group traits, such as group size. The size of social groups varies widely among animals, and its optimum can be viewed as a collective outcome where group members weigh the benefits and costs of remaining in such groups (Tovah et al., 2023; Popp & Dornhaus, 2024). However, group size differences may in turn lead to individual variation in behaviour. More research is needed to investigate how the social environment influences an individual’s behaviour. Third, the SEM is built upon existing knowledge of the burying beetle system and prior multiple regression analyses. SEM results should be interpreted within the context of the hypothesis, that is, ecological and intrinsic factors determine group breeding and social interactions within groups, as well as the behaviour of individuals involved. Animal groups and their social dynamics are shaped by a complex interplay of ecological and intrinsic factors, thus forming complex networks of causal relationships. However, the SEM analysis is limited by the number of measured variables included, which may underestimate other significant causal pathways. Despite this limitation, SEM remains a valuable tool for exploring cause-and-effect processes in ecological and social systems, offering a deeper understanding of group breeding dynamics.

## Conclusion

To conclude, our findings on burying beetles provide insights in how ecological mechanisms and intrinsic factors shape group formation and influence potential benefits of group breeding. Initial aggregation of conspecifics arises from abundant resources and low levels of interspecific competition, which in turn facilitates fluid group dynamics and individual behaviour within groups. Our results suggest that individuals do not necessarily gain enhanced fitness benefits from group breeding, but that both ecological and intrinsic factors play crucial roles in shaping group breeding and individual decisions to stay within a group. Our study provides a mechanistic understanding of the ecological drivers of group formation and the subsequent behavioural plasticity of the individuals involved. By integrating ecologically-driven constraints with intrinsic individual traits, we sought to offer a robust framework for understanding not only of group dynamics but also of the evolution of animal sociality. Our study also highlights the importance of analyzing the burying beetle breeding cycle in five functional phases. This granular approach allows us to untangle the complex relationship between resource competition and social stability at different phases. Future research should investigate resource allocation and reproductive skew among individuals within groups using parentage analyses. This approach will help to understand how social life and dynamics shape conflicts within groups, individual reproductive strategies, and the evolution of social behaviour in animals.

